# Out of breath: overcoming oxygen depletion in high-cell-density volumetric bioprinting

**DOI:** 10.64898/2026.12.28.777081

**Authors:** Riccardo Rizzo, Maëlyne Nguyen, Qianyi Zhang, Felix Wechsler, Christophe Moser

## Abstract

Tomographic volumetric additive manufacturing (TVAM) is a rapid, layerless printing technique capable of producing complex, centimeter-scale objects within seconds. While it has recently gained traction in bioprinting, fabricating biomimetic constructs at physiologically relevant cell densities faces two barriers. First, cells scatter light, reducing optical contrast, which can be compensated for by optimizing the projected patterns. Second, cells consume oxygen, a key inhibitor of free-radical polymerization. In sealed vials, cellular respiration progressively depletes dissolved oxygen, eroding the chemical contrast required for threshold-based printing. At cell densities of 2 × 10^7^ cells mL^−1^, this inhibition window collapses within minutes, leading to uncontrolled polymerization and preventing the fabrication of complex, perfusable architectures. Here, we decouple chemical inhibition from cellular metabolism by supplementing gelatin methacryloyl (Gel-MA) bioresins with stable nitroxide radicals from the TEMPO (2,2,6,6-tetramethylpiperidin-1-oxyl) family which can be introduced at concentrations well above the solubility limit of oxygen. Combined photorheological and cytotoxicity assessments identified 4-carboxy-TEMPO (4cTEMPO) as a promising inhibitor. Its addition in substantial excess over dissolved oxygen stabilized the printing window for at least one hour, enabling reproducible fabrication of biomimetic perfusable vascular models featuring 450–600 µm channels at cell densities of 2–3 × 10^7^ cells mL^−1^, with cell viability exceeding 90%. This approach also enabled direct printing within pre-assembled microfluidic chips. Finally, combining chemical inhibition with refractive-index matching using iodixanol further extended the printable cell density to 6 × 10^7^ cells mL^−1^ the highest reported for TVAM to date. This work addresses a critical yet often overlooked bottleneck in high-cell-density TVAM by establishing chemical stability as a prerequisite for reliable printing in cell-laden bioresins. Together, these complementary chemical and optical strategies overcome two fundamental barriers to high-cell-density bioprinting, providing a missing piece towards the fabrication of complex, perfusable tissue constructs at physiologically relevant cell densities.

## 1. Introduction

### 1.1. TVAM bioprinting and the high-cell density challenge

Light-based fabrication has emerged as a versatile platform for engineering complex biological structures.^1–3^ Within this field, tomographic volumetric additive manufacturing (TVAM) stands out because it forms the whole object at once rather than layer by layer, producing centimeter-scale, geometrically complex constructs within seconds to tens of seconds (**Figure 1A**).^4–6^ In TVAM, a sequence of light patterns, each computed for a specific projection angle, is sent onto a rotating vial containing the photoresin. Together, these patterns build up a three-dimensional light-dose distribution: where the cumulative dose exceeds the gelation threshold of the resin, the target object forms, while regions that receive a lower dose remain liquid and are washed away after printing.

**Figure 1.**
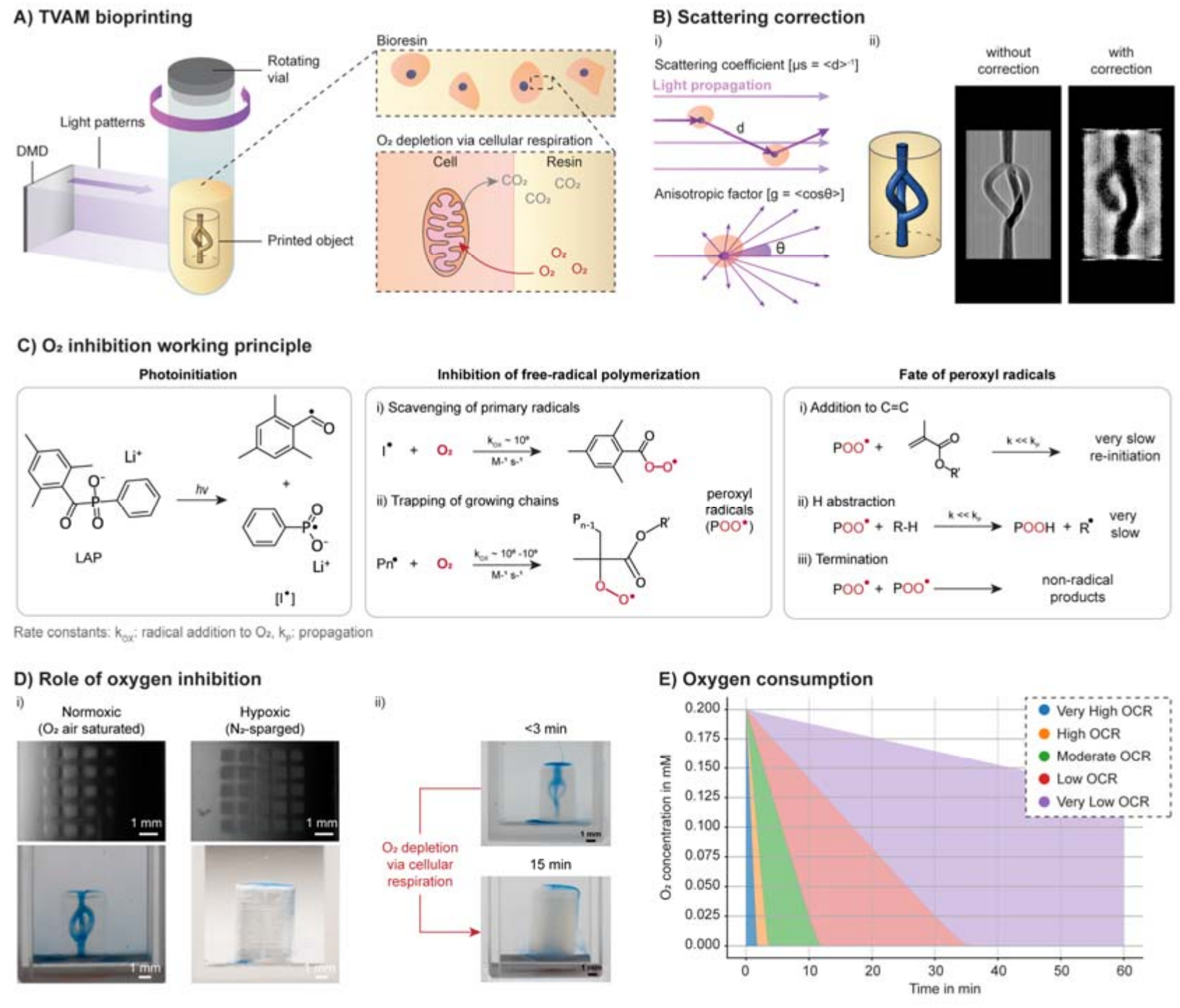
Challenges of TVAM bioprinting in high cell density resins. A) Schematic of TVAM bioprinting illustrating oxygen depletion via cellular respiration. B) Schematics of scattering coefficient and anisotropic factor (left), and examples of vasculature model patterns (0° angle) optimized without and with scattering corrections using Dr.TVAM (right). C) Schematic of the inhibition role of oxygen in free-radical chain-growth mechanism. D) Dose test (top) and vasculature model prints (bottom) under normoxic and hypoxic conditions in cell-free 10% Gel-MA / 0.05% LAP resin (i). When oxygen is significantly reduced via N_2_ sparging (mimicking loss by cell respiration), the chemical contrast needed for TVAM is lost. (ii) The same loss arises from cell respiration alone. A bioresin containing 2 × 10^7^ HFF mL^−1^ printed within 3 min of preparation retains enough dissolved oxygen for a successful print (top), whereas after just 15 min in the sealed vial the chemical contrast has vanished and the construct is overpolymerized (bottom). E) Simulated oxygen depletion over time in bioresin containing 2×10^7^ cells mL^-1^ with different oxygen consumption rates (OCR, Very High: 100 amol cell^-1^ s^-1^, High: 50 amol cell^-1^ s^-1^, Moderate: 15 amol cell^-1^ s^-1^, Low: 5 amol cell^-1^ s^-1^, Very Low: 1 amol cell^-1^ s^-1^). The initial oxygen concentration (0.2 mM) was selected as an estimate of the oxygen concentration in pure water at 37 °C.

Because printing is contactless and the object forms while suspended in the resin, TVAM avoids the shear stress that cells experience during extrusion, needs no supports for overhangs and cavities, and can print around pre-existing objects (overprinting). It is compatible with a wide palette of cytocompatible hydrogels,^7^ and biomedical applications ranging from tissue engineering^5,8,9^ to organ-on-chip^10,11^ have been explored.

Notably, reproducing physiologically relevant tissue architectures often relies on the ability to bioprint at cell densities comparable to those found in native tissues.^12,13^ Native human tissues contain on the order of 10^7^–10^9^ cells mL^−1^, whereas engineered tissues are typically fabricated at 10^6^–10^7^ cells mL^−1^.^14^ Because light must propagate through the vial to reconstruct complex three-dimensional dose distributions, TVAM has been considered unsuitable for high-cell-density applications, where pronounced light scattering can compromise pattern fidelity. Consequently, its potential in this area has remained largely unexplored. We only recently pushed TVAM into the 10^7^ cells mL^−1^ range by exploiting projection patterns optimized to account for cell scattering.^15^

### 1.2. Optical contrast and scattering correction

Designing the patterns for TVAM is an inverse light-transport problem: finding the set of projections that produces a target three-dimensional dose distribution.^4,6,16,17^ We recently introduced Dr.TVAM,^17,18^ an open-source framework that solves this problem with physically based differentiable rendering, implemented on top of the Mitsuba 3 renderer.^19^

The printer is represented as a virtual scene comprising the digital micromirror device (DMD), the vial and the resin (**Figure 1A**), each with its optical properties. A Monte Carlo ray tracer simulates light propagation through this scene, including absorption, reflection, refraction and scattering, and gradient-based optimization iteratively updates the patterns until the simulated dose distribution matches the target.

The objective is optical contrast: in-target voxels must receive a cumulative light dose (intensity × exposure time) above an upper threshold that ensures gelation, while out-of-target voxels must remain below a lower threshold at which the resin stays liquid (**Supplementary Information, Figure S1**).

Cells make this contrast harder to achieve. Refractive-index mismatches between cellular and subcellular components and the surrounding medium scatter light, predominantly in the forward direction, which blurs the projected patterns and redistributes dose from in-target to out-of-target regions.^15^ The effect grows with cell density and is most severe for negative features such as channels, which scattered light tends to fill. Critically, these are common features in biologically relevant microstructures such as epithelial and endothelial lumens.

Because cells act as scattering elements, they can be included in the Dr.TVAM simulation. Two parameters describe them: the scattering coefficient (μ_s_), the probability per unit path length that a photon is scattered, and the anisotropy factor (g), the mean cosine of the scattering angle, which sets the shape of the phase function describing the direction a photon takes after scattering (**Figure 1B-i**). With experimentally measured values of μ_s_ and g, Dr.TVAM computes patterns that pre-compensate for scattering-induced distortions, effectively mitigating the effects of high cell densities through a physically informed approach (**Figure 1B-ii**).^15^

### 1.3. Chemical contrast and the role of O_2_ inhibition in TVAM

Light transport can accurately predict how the dose is distributed in the vial, even in cell-scattering media, but ultimately whether a voxel gels depends on the photochemistry of the resin. Because out-of-target regions in TVAM are also illuminated, the resin must tolerate a certain dose without gelling, which requires an inhibition mechanism (**Supplementary Information, Figure S1**). Most bioresins rely on free-radical chain-growth polymerization, for which dissolved oxygen acts as the inhibitor. Consider gelatin methacryloyl (Gel-MA) with lithium phenyl-2,4,6-trimethylbenzoylphosphinate (LAP), arguably the most widely used photoresin in the field.^20,21^

Upon absorbing a photon (typically at 365–405 nm), LAP cleaves into a 2,4,6-trimethylbenzoyl (acyl) radical and a phenylphosphinoyl radical (**Figure 1C**). These initiating radicals add to methacryloyl double bonds and start propagating chains. Oxygen, however, rapidly reacts with carbon-centered radicals, converting initiating and propagating radicals into peroxyl radicals that add to methacrylates too slowly to sustain chain growth. Polymerization is therefore suppressed during an induction period, until the photogenerated radicals have consumed most of the dissolved oxygen. Only then do chains grow and the resin reach its gel point. This induction period sets the lower threshold, and is key to obtaining a chemical contrast (**Supplementary Information, Figure S1**). A print succeeds when the optical contrast delivered by the patterns fits within this chemical contrast.

Since oxygen plays a critical role in light-based 3D printing, its concentration and gradients can cause printing artifacts such as the *Pandoro effect*.^22^ Oxygen concentration, spatial gradients, and diffusion length can therefore be incorporated into chemistry-aware ray-optics^16,22^ or wave-optics frameworks^23,24^ to account for oxygen-mediated inhibition and compensate for the resulting printing artifacts, ultimately improving print fidelity.

However, this strategy has a fundamental limitation: when oxygen becomes locally depleted, the chemical contrast required for threshold-based polymerization is lost, and volumetric printing fails. This limitation becomes particularly relevant in highly cellular bioresins, where cellular respiration can rapidly deplete oxygen.

### 1.4. Overcoming cell-respiration-induced O_2_ depletion

In tissue engineering, oxygen depletion is a well-recognized challenge in thick, densely cellular constructs, leading to hypoxic and ultimately necrotic regions.^25^ Macroporous scaffolds and perfusable vascular networks are therefore commonly employed to overcome these mass-transport limitations.^26–30^ In TVAM, however, cellular oxygen consumption introduces an additional challenge that arises even before fabrication begins. To prevent the *Pandoro effect*,^22^ the cell-laden Gel-MA resin is sealed within the printing vial (**Supplementary Information, Figure S2**), and allowed to thermally gel before printing. During this period, oxygen is no longer replenished, while encapsulated cells continue to consume it through respiration, progressively depleting the available oxygen within the resin. As a result, the chemical contrast shrinks continuously from the moment the vial is sealed until the inhibition window disappears entirely.

Here, we decouple chemical contrast from cell metabolism by adding to the bioresin inhibitors that cells do not consume through respiration: stable nitroxide radicals of the TEMPO (2,2,6,6-tetramethylpiperidin-1-oxyl) family. We explored their impact on photopolymerization kinetics and cytocompatibility, and identified an optimal candidate that ensures excellent viability (>90%) and reproducible printing at 2-6×10^7^ cells mL^-1^, including directly inside pre-assembled microfluidic chips (TVAM-in-a-chip approach^10^). Taken together, these optical (scattering compensation) and chemical (external inhibition) strategies pave the way for bioprinting complex, physiologically relevant tissues using TVAM.

## 2. Results and discussion

### 2.1. Cell respiration challenge in TVAM

The presence of a gelation threshold and thus chemical contrast of a resin can be measured directly with a dose test.^31^ Using the same TVAM setup later adopted for printing, a static cuvette is filled with photoresin (10% Gel-MA, 0.05% LAP) and exposed to an array of squares that receive different light doses (intensity x time) (**Figure 1D-i**)(**Supplementary Information, Figure S3**). Under normoxic conditions the dissolved oxygen inhibits polymerization and guarantees that below a certain dose no gelation occurs (no printed squares visible). This chemical contrast enables TVAM prints of a vasculature model featuring perfusable channels (**Figure 1D-i**). When the same resin is sparged with nitrogen, an inert gas, to displace the dissolved oxygen, the inhibition period disappears and gelation sets in even at the lowest doses. Under hypoxic conditions the absence of an inhibition threshold inevitably leads to an overpolymerized print (**Figure 1D-i**). Notably, the optical contrast delivered by the patterns can still produce a gradient in crosslinking, so the outline of the vascular model remains visible, but the channels are filled and cannot be perfused. Oxygen consumption by cells has the same effect.^15^ If printing occurs very rapidly after bioresin preparation (e.g., < 3 min), there is enough dissolved oxygen for a successful print, whereas after just a few more minutes in the sealed vial the chemical contrast vanishes and the construct is inevitably overpolymerized (**Figure 1D-ii**). This issue has severely limited TVAM in the bioprinting space.

Cells consume oxygen mainly through mitochondrial oxidative phosphorylation to generate ATP, with a smaller, cell-type-dependent contribution from non-mitochondrial oxidases.^32,33^ When bioprinting at low cell densities, or in thin gels exposed to continuous oxygen replenishment, this consumption has a negligible effect on photoresin kinetics. At tens of millions of cells mL^−1^ in airtight containers, however, the situation changes markedly, as a simulation of oxygen depletion in our setup at 2 × 10^7^ cells mL^−1^ shows (**Figure 1E**). The initial oxygen concentration is set to 0.2 mM, close to air saturation in water at 37 °C, the temperature at which 10% Gel-MA is dissolved and mixed with the cells. To mimic our sealed vials (**Supplementary Information, Figure S2**), no oxygen replenishment is considered. How fast a sealed cell-laden resin loses its oxygen depends on both cell density and the cells’ oxygen consumption rate (OCR), the amount of oxygen a cell consumes per unit time, usually given in amol cell^−1^ s^−1^. OCR varies widely, from below 1 amol cell^−1^ s^−1^ in erythrocytes, which lack mitochondria, to above 350 amol cell^−1^ s^−1^ in metabolically demanding cells such as freshly isolated hepatocytes and rapidly proliferating tumor cells.^32^ For OCRs typical of most mammalian cells, from low (5 amol cell^−1^ s^−1^) through moderate (15 amol cell^−1^ s^−1^) and high (50 amol cell^−1^ s^−1^) to very high (100 amol cell^−1^ s^−1^), the dissolved oxygen is fully consumed within about 2 to 35 min, and proportionally faster at higher cell densities (**Supplementary Information, Figure S4**).

Even in the unusual case of very low OCR (≤1 amol cell^−1^ s^−1^), oxygen falls by 50% in about 1.5 h, losing roughly 10% every 15–20 min. Because the inhibition dose scales with the dissolved oxygen concentration, the printing dose would still have to be readjusted during a sequence of prints spanning several tens of minutes. This motivates our strategy: supplementing the resin with an inhibitor that cells do not consume through respiration, at a concentration well above that of dissolved oxygen, so that cellular metabolism has only a marginal effect on the inhibition threshold.

### 2.2 TEMPO derivatives as external inhibitors

To make the chemical contrast independent of cell metabolism, we turned to stable nitroxide radicals of the 2,2,6,6-tetramethylpiperidin-1-oxyl (TEMPO) family. In these molecules, the unpaired electron on the N–O group is shielded by four α-methyl groups, which prevents the nitroxides from reacting with each other and makes them persistent in aqueous solution at room temperature.^34,35^ Nitroxides do, however, react rapidly with carbon-centered radicals (**Figure 2A**).^36–38^ After LAP cleaves upon light absorption, they intercept the radicals at two points: (i) they scavenge the initiating radicals, forming inert adducts, and (ii) they trap growing chains, capping the chain end and terminating it. Both reactions proceed with rate constants of order 10^8^–10^9^ M^−1^ s^−1^, orders of magnitude faster than the propagation rate constant of methacrylates (k_p ∼ 10^2^–10^4^ M^−1^ s^−1^).

**Figure 2.**
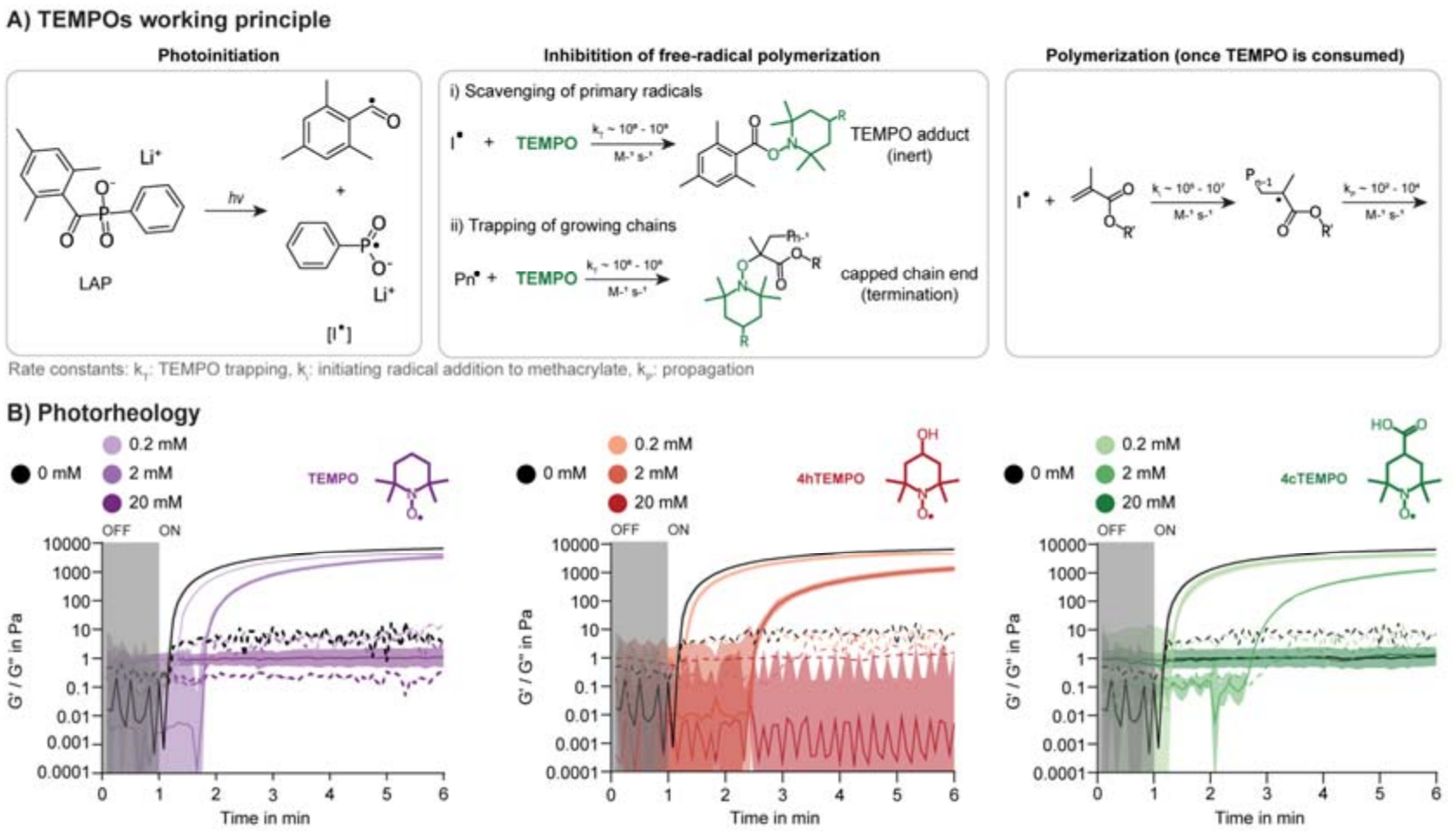
Tunable inhibition with TEMPO derivatives. A) Schematic of the inhibition role of TEMPO in free-radical chain-growth mechanism. B) Photorheology of Gel-MA 10% in the presence of 0, 0.2, 2 and 20 mM of TEMPO (left), 4-hydroxy-TEMPO (centre), or 4-carboxy-TEMPO (right). Illumination at 400 nm (10 mW cm^-2^) is initiated after one minute. G’ in solid lines and G’’ in dashed lines.

Chain growth is therefore effectively suppressed until the nitroxide is locally consumed, and only then does the resin polymerize and gel (**Figure 2A, right**). Nitroxides differ from oxygen in two ways. First, cells do not consume them through respiration, although partial reduction to hydroxylamines can still occur in the cell.^39–41^ Second, they can be added well above the air-saturated O_2_ concentration in water (∼0.2 mM at 37 °C), so the inhibition threshold is set by formulation rather than by the gas content of the resin. On this basis we first compared three candidates of the TEMPO family (**Figure 2B**). TEMPO, the parent compound; 4-hydroxy-TEMPO (4hTEMPO, also known as TEMPOL), a hydrophilic derivative widely studied as an antioxidant and radioprotector;^42,43^ 4-carboxy-TEMPO (4cTEMPO), which carries a carboxylate and is therefore negatively charged at physiological pH.

We assessed the effect of each nitroxide on photopolymerization kinetics by photorheology of 10% Gel-MA with 0.05% LAP under 400 nm irradiation (10 mW cm^−2^, light switched on after 60 s) (**Figure 2B**)(**Supplementary Information, Figure S5)**. Without nitroxide, the storage modulus (Gl1) rose within seconds of irradiation and reached about 6.5 kPa. All three nitroxides delayed gelation in a concentration-dependent manner, confirming that they inhibit the chain-growth polymerization of Gel-MA. 4hTEMPO and 4cTEMPO behaved almost identically and produced longer induction periods than TEMPO at 2 mM. At 0.2 mM (∼ O_2_ concentration at 37 °C), the onset of gelation was barely delayed. At 2 mM (10x O_2_ concentration at 37 °C), gelation began about 1.5-1.7 min after the light was switched on, and at 20 mM (100x O_2_ concentration at 37 °C), no gelation occurred within 5 min of irradiation. This behavior is consistent with stoichiometric radical scavenging. 0.05% LAP (1.7 mM) can generate at most 3.4 mM initiating radicals, so 20 mM nitroxide exceeds the total radical supply and prevents gelation altogether, whereas 2 mM consumes most of it, which contributes to the significant gelation delay and lower final modulus. Overall, these results show that the TEMPO derivatives affect Gel-MA photopolymerization, and that the inhibition threshold can be tuned by the nitroxide concentration relative to the photoinitiator concentration.

### 2.3. TEMPO derivatives cytocompatibility

TEMPO is an established inhibitor in non-biological volumetric printing.^44–46,23^ In bioprinting, however, it has been avoided most probably because of concerns about cytotoxicity and genotoxicity.^39,47^ Interestingly, in a previous toxicology study on TEMPOs,^47^ Guo et al. attributed the lower toxicity of the derivatives to their reduced lipophilicity and hence cell membrane permeability and accumulation. Membrane permeability matters for a second reason: neutral nitroxides cross the plasma membrane and can be reduced intracellularly to the corresponding hydroxylamines.^40,41,48,49^ Charged nitroxides, by contrast, are largely excluded from cells and thus their inhibition stability is preserved.^40,41^ Among our three candidates, 4cTEMPO carries a carboxylic acid group which, at physiological pH, is almost fully deprotonated.

We first exposed human foreskin fibroblasts (HFF) to 0.2, 2 and 20 mM of each nitroxide for 2 h without light. We measured metabolic activity with a CCK-8 assay immediately after exposure (acute toxicity) and after 24 h of recovery (delayed toxicity) (**Figure 3A**). At both time points, metabolic activity remained between about 85% and 110% of untreated controls for all derivatives and concentrations, with no significant differences between them. Without light, therefore, all candidates were well tolerated at up to 20 mM.

**Figure 3.**
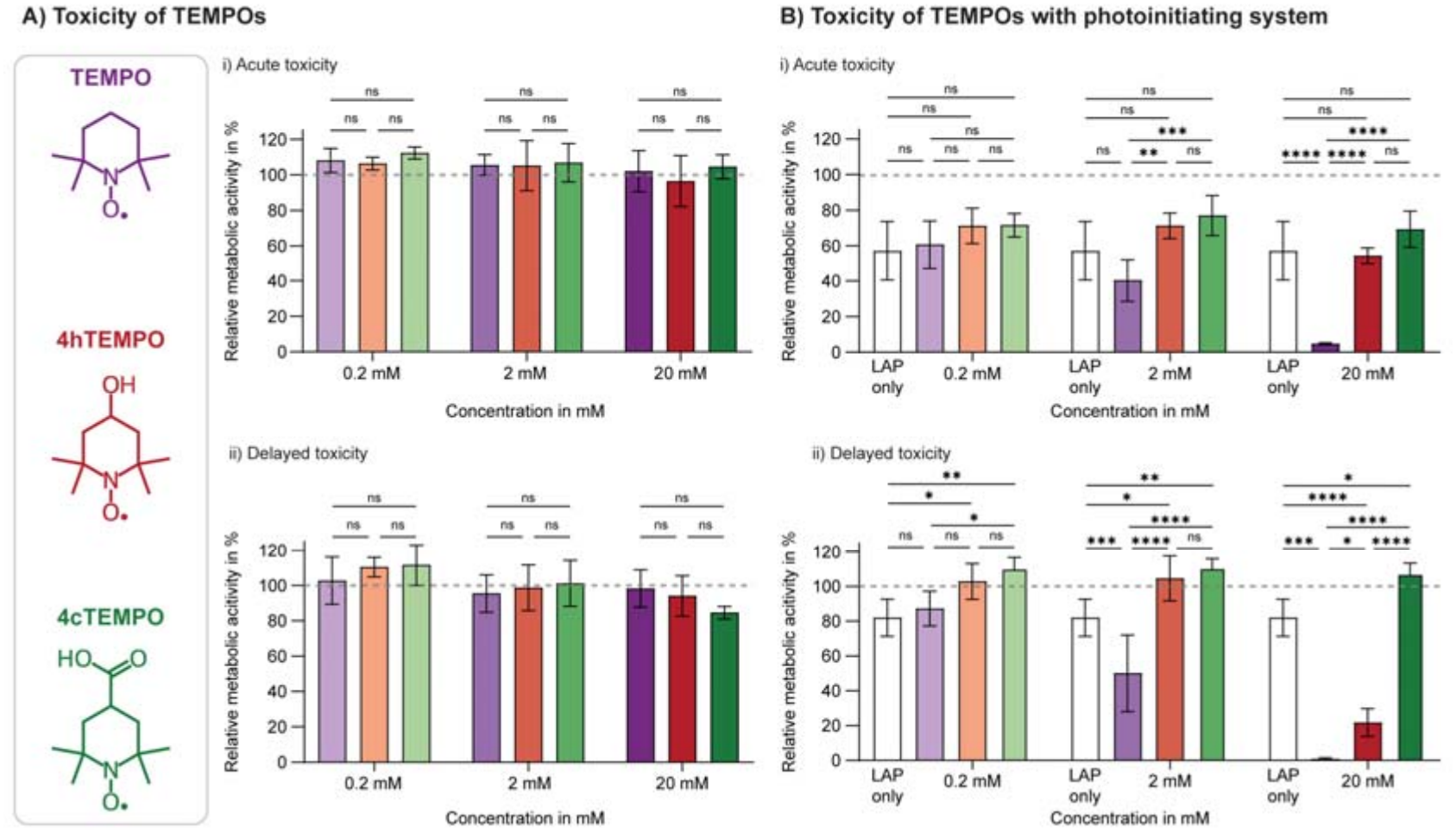
Cytocompatibility of TEMPO derivatives. A) CCK8 assay results showing no acute (i) or delayed (ii) cytotoxicity in human foreskin fibroblasts when exposed for 2 hours to 0.2, 2 or 20 mM of TEMPO, 4-hydroxy-TEMPO (4hTEMPO), or 4-carboxy-TEMPO (4cTEMPO). B) CCK8 acute (i) and delayed (ii) assay results under photoinitiator (LAP) and light exposure conditions reveal a reduction in metabolic activity induced by TEMPO and 4hTEMPO compared to 4cTEMPO. 4cTEMPO exhibits no detectable cytotoxicity in all cases and a protective effect at the delayed time point when compared with the LAP-only control. 100% dash line refers to negative, untreated controls.

During printing, however, cells are exposed to the nitroxide while photogenerated radicals are present. We therefore repeated the assay with cells exposed to light in the presence of 0.05% LAP (**Figure 3B**). LAP and light alone reduced metabolic activity to about 50% immediately after exposure, with partial recovery to about 80% at the delayed time point. Under these conditions, the three nitroxides behaved very differently. TEMPO became harmful in a concentration-dependent manner. At 2 mM it significantly reduced acute and delayed metabolic activity compared to 4hTEMPO and 4cTEMPO, and at 20 mM it almost abolished metabolic activity at both time points. 4hTEMPO was well tolerated up to 2 mM but reduced delayed metabolic activity to about 22% at 20 mM. In contrast, 4cTEMPO showed no toxicity at any concentration compared to LAP-only control. At the delayed time point it raised metabolic activity above the LAP-only control at all three concentrations, suggesting a protective effect.

Overall, toxicity appeared only when nitroxides were combined with photogenerated radicals, and, in line with previous studies, its ranking followed expected lipophilicity: TEMPO > 4hTEMPO >> 4cTEMPO. Therefore, we selected 4cTEMPO for subsequent bioprinting experiments.

### 2.4. TVAM bioprinting at high cell density

Having established 4cTEMPO as a cytocompatible inhibitor, we used it 7.5-fold excess over the initial oxygen concentration to bioprint high cell density vascular models. The 4cTEMPO concentration of 1.5 mM was chosen for two reasons. First, to minimize the dose changes due to oxygen consumption, which in this case would account for a maximum of 12% of inhibition change (1.7 mM total summing up 1.5 mM 4cTEMPO and 0.2 mM oxygen) (**Supplementary Information, Figure S6**). Second, higher concentrations led to extremely long printing times (as could be predicted by the photorheology observations, see **Figure 2B**), making the process impractical.

We tested our 10% Gel-MA, 0.05% LAP resin supplemented with 1.5 mM 4cTEMPO in 5 mm diameter glass vials targeting the biomimetic vascular model generated via the algorithm proposed by Sexton et al.,^50^ and used in our previous work (**Supplementary Information, Figure S7**).^51^

First, we printed at 2 × 10^7^ human foreskin fibroblasts (HFF) mL^−1^ (**Figure 4A**). As discussed above, the TVAM patterns were optimized using physically accurate scattering correction based on experimentally measured, and cell-specific scattering values (μ_s_= 10.8 mm^-1^ at 2×10^7^ cells mL^-1^, g = 0.986). The highly scattering constructs were successfully printed and shown to be perfusable after development by infusion of a blue dextran solution through the channels (**Figure 4A-i**). Live/dead confocal imaging at the inlet (top) and after the branching (middle) confirmed that the channels remained open along the construct (**Figure 4A-ii**) and maintained excellent viability across three days of culture (**Figure 4A-iii**). Viability was 99.2 ± 0.3% (top) and 88.8 ± 7.4% (middle) at day 1, and 92.6 ± 5.2% and 93.1 ± 2.9% at day 3, with no significant difference detected between the two sections at either time point (**Figure 4A-iii**). Printing at this density was previously possible only within an extremely short time window (<3 min) by relying on the dissolved oxygen of a freshly prepared resin (**Figure 1D-ii**).^51^ Here the chemical contrast is set by the formulation, and the construct quality is preserved during the ∼1 h long printing session (n = 6), despite the expected depletion of most of the oxygen (**Figure 1E**) before the print.

**Figure 4.**
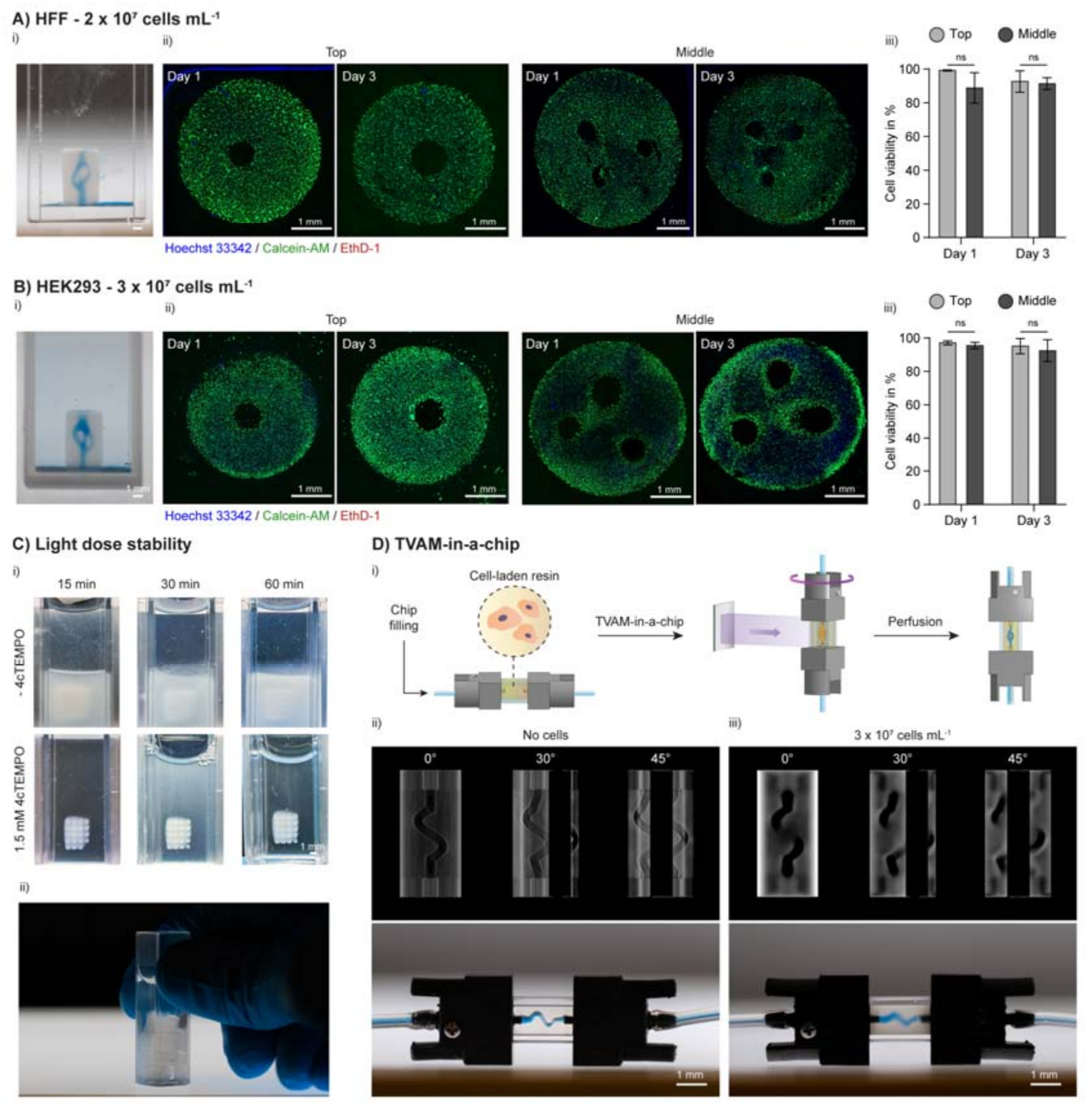
TVAM bioprinting of vasculature models at high cell densities. A) Successful bioprinting at 2×10^7^ human foreskin fibroblasts (HFF) mL^-1^. Picture of printed construct perfused with blue-dextran solution (i). Live-Dead confocal imaging (ii) and viability graphs (iii) of Top and Middle sections at day 1 and day 3 of culture showing open channels and excellent viability (∼90-99% across all conditions). B) Successful bioprinting at 3×10^7^ human embryonic kidney 293 cells (HEK293) mL^-1^. Picture of printed construct perfused with blue-dextran solution (i). Live-Dead confocal imaging (ii) and viability graphs (iii) of Top and Middle sections at day 1 and day 3 of culture showing open channels and excellent viability (∼93-97% across all conditions). C) Dose test in 10% Gel-MA containing 3 × 10^7^ HEK293 cells mL^−1^, without (5-8 s) and with (80 s) external inhibitor, after washing in warm PBS (i). Without inhibitor, oxygen depletion causes uncontrolled polymerization and complete resin gelation. With inhibitor, the threshold dose remains stable (4% variation) over 60 min, preserving washability. Fourteen vascular models printed in a single session (ii). D) Demonstration of high cell density (3×10^7^ HEK293 mL^-1^) bioprinting of perfusable spiral model in a microfluidic chip via TVAM-in-a-chip (i) approach. Example of patterns optimized for cell-free (ii) and cell-laden (iii) resins, and respective pictures of successful prints.

As previously noted,^51^ we found that different cell types exhibit similar anisotropic factor (g = 0.985-0.986), but can significantly differ in their scattering coefficient. Leveraging this observation, we then raised the density to 3 × 10^7^ cells mL^−1^ using human embryonic kidney 293 (HEK293) cells, which scatter less than fibroblasts (μ_s_= 7.1 mm^-1^ at 2×10^7^ cells mL^-1^, g = 0.986), and can therefore tolerate a higher density at a given vial diameter (**Figure 4B**). Perfusable constructs with open channels were again obtained (**Figure 4B-i**,**ii**), with viability of 97.6 ± 0.3% (top) and 96.3 ± 1.0% (middle) at day 1 and 95.9 ± 3.1% and 93.2 ± 4.8% at day 3, without a significant top-to-middle difference (**Figure 4B-iii**).

A practical consequence of decoupling the inhibition threshold from cell metabolism is that the chemical contrast is preserved and the printing dose no longer significantly drifts while the resin waits in the vial (**Figure 4C-i**). A dose test at different time points of a resin containing 3 × 10^7^ HEK293 mL^−1^ with and without 1.5 mM 4cTEMPO clearly shows this effect. Without external inhibitor no threshold is present, and the whole resin volume is polymerized, even outside of the exposed areas. The addition of 1.5 mM 4cTEMPO stabilized the dose, with only minimal change detected over 60 min possibly reflecting partial inhibitor reduction to hydroxylamine through interactions with extracellular or cell-associated reducing species. This stability translates directly into reproducibility: Figure 4C-ii shows 14 vascular constructs printed over a single hour-long printing session.

Importantly, adding a significant excess of external inhibitor comes at a cost: increased printing time. In fact, the resin still requires inhibitor (oxygen and 4cTEMPO) to be consumed to trigger the chain-growth polymerization and subsequent gelation. At the same laser power and rotation speed, 4cTEMPO increases printing time ∼9–10-fold (**Supplementary Information, Figure S8**). Notably, given the intrinsically rapid nature of TVAM, these prints remain significantly faster than other methods at this scale while maintaining the capability to print high resolution negative features. For example, with the conditions used in this study, each cell-laden vasculature model was printed in 120 s. In addition, it is also important to consider that we printed at a maximum laser intensity of

∼45-88 mW cm^-2^ (255 value in greyscale patterns). Increasing laser intensity, pattern efficiency, LAP concentration, polymer concentration or degree of substitution would further reduce the printing time.

Finally, we exploited this formulation to print directly inside pre-assembled microfluidic chips, an approach we recently introduced and termed TVAM-in-a-chip (**Figure 4D-i**).^10^ The projection patterns for the unconventional square chip geometry and overprinting scenario (printing around pre-existing and light-occluding inlets) were computed with Dr.TVAM (**Figure 4D-ii**). To print in the presence of cells, we additionally included the scattering correction, which visibly blurred and lowered the intensity in the channel areas, pre-compensating for the redistribution of dose that the cells would otherwise cause (**Figure 4D-ii-iii**). Using these patterns we demonstrate TVAM-in-a-chip of a perfusable spiral channel at 3 × 10^7^ HEK293 mL^−1^. The channel was perfused with blue dextran through the chip connectors and tubing without any post-printing assembly step (**Figure 4D-iii**).

### 2.5. Pushing the boundary with optical tuning

With oxygen depletion no longer setting the limit, the maximum printable cell density is governed by optical contrast, and therefore by the optical depth of the vial (μ_s_ + μ_a_)·D. At a fixed vial diameter (D) and photoinitiator concentration (main contributor to resin attenuation coefficient μ_a_), raising the cell density further requires lowering the scattering coefficient (μ_s_) itself. Cells scatter because of the refractive index mismatch between their cellular and subcellular components (n ∼1.37-1.54)^52–55^ and the surrounding aqueous resin (n ∼1.35). As first shown in TVAM by Bernal et al.,^5^ adding a biocompatible contrast agent that raises the refractive index of the medium, such as iodixanol (IDX),^56^ reduces this mismatch, and thus μ_s_ (**Figure 5A-i-ii**).^51^

**Figure 5.**
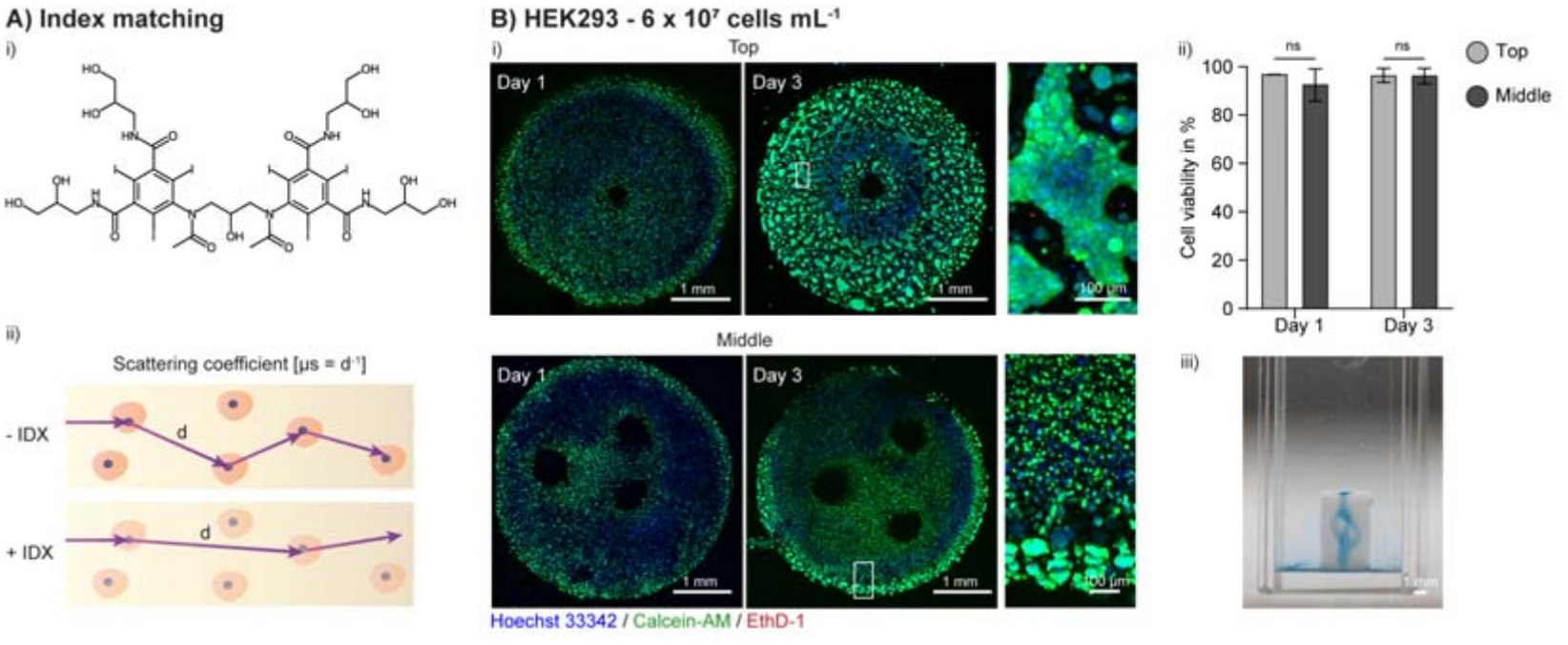
Extending cell-density limit via modulation of resin refractive index. A) Iodixanol structure (i), and illustration of its impact on cell-laden resin scattering coefficient (ii). B) Successful bioprinting at 6×10^7^ human embryonic kidney 293 cells (HEK293) mL^-1^. Live-Dead confocal imaging (i) and viability graphs (ii) of Top and Middle sections at day 1 and day 3 of culture showing open channels and excellent viability (∼92-97% across all conditions). Picture of printed construct perfused with blue-dextran solution (iii).

By combining 30% IDX with 1.5 mM 4cTEMPO, we printed the vascular model at the unprecedented cell density of 6 × 10^7^ HEK293 mL^−1^ (**Figure 5B**), twice that achieved without index matching. The constructs retained open, perfusable channels, as confirmed by infusion of blue dextran (**Figure 5B-iii**), and viability remained high in both sections throughout culture: 96.7 ± 0.1% (top) and 92.4 ± 5.4% (middle) at day 1, and 96.4 ± 2.4% and 96.1 ± 2.6% at day 3, with no significant difference between sections at either time point (**Figure 5B-i**,**ii**). The high initial cell density promoted visible epithelial patch formation on the gel surface after 3 days in culture, while embedded cells remained round (**Figure 5B-i**, close ups). For reference, these prints exceed the density of native articular cartilage (∼10^7^ cells mL^−1^),^57^ lie within a factor of two of that of liver and myocardium (∼10^8^ cells mL^−1^),^58^ and are above the 4×10^7^ cells mL^−1^ threshold reported for spontaneous contraction of engineered cardiac tissue,^59^ opening the way to a number of tissue engineering applications.

## 3. Conclusion and outlook

The barrier to high-cell-density TVAM is not optical alone. In a sealed vial, respiring cells consume the dissolved oxygen that sets the inhibition threshold, and no amount of pattern optimization can recover it. In this work we show that replacing oxygen with metabolically stable nitroxides removes this dependency, making inhibition independent of gas content and cellular activity. Among the three TEMPO derivatives tested, 4cTEMPO offered the best balance of inhibition efficiency and cytocompatibility. At 1.5 mM, it enabled reproducible printing of perfusable biomimetic vascular models at 2–3 × 10^7^ cells mL^−1^ over hour-long sessions, maintaining above 90% viability, and was equally effective in pre-assembled microfluidic chips via the TVAM-in-a-chip approach. With chemical inhibition stabilized, refractive-index matching reduced optical scattering, extending the printable cell density to 6 × 10^7^ cells mL^−1^. Together, these complementary chemical and optical strategies substantially expand the operating window of TVAM, overcoming limitations that neither approach could address alone.

Looking forward, two aspects deserve consideration. First, even with an accurate physical simulation of the print, such as that offered by Dr.TVAM and other ray-tracing tools, printing success depends strongly on the target geometry: a solid sphere is far more forgiving than a vascular model dominated by negative features. Second, and inseparably, it depends on the resin properties and the vial size. At a given resin formulation, what sets the limit is the optical depth of the vial, (μs + μa)·D, that is, the number of scattering and absorption events a ray accumulates while crossing it. For a given optical depth, reducing the vial diameter allows a proportionally higher scattering coefficient, so cell densities even higher than those reported here should be reachable in vials below 5 mm. The same scaling constrains larger prints. Taking the maximum printable density to vary inversely with vial diameter, and anchoring it at the 3 × 10^7^ HEK293 cells mL^−1^ demonstrated here in a 5 mm vial, the recent “large” 4–5 cm TVAM prints^60,61^ would be limited to roughly 3-4 × 10^6^ cells mL^−1^, with 30% IDX raising both by about a factor of two. At such physics-limited cell concentrations, oxygen depletion would still affect the print quality, but to a much lesser extent (**Supplementary Information, Figure S4**). External 4cTEMPO could then be substantially reduced or omitted altogether for low-OCR cells.

Finally, in addition to optical tuning with IDX, another strategy to further reduce μ_s_ relies on the illumination wavelength. Moving away from blue towards green-^62^ and red-light TVAM^63^ would further lower the scattering coefficient and thus expand the cell density limit of this technique.

## 4. Materials and methods

### 4.1. Synthesis of gelatin-methacryloyl (Gel-MA)

20 g type A porcine gelatin powder (Sigma, G2500) was fully dissolved at 10% w/v in phosphate buffered saline (PBS) at 45 °C. 11 mL of methacrylic anhydride (Sigma) was added dropwise under vigorous stirring. The reaction was left to proceed at 45 °C for 1.5 h. The solution was then centrifuged for 10 min at 4000 rpm to remove excess methacrylic acid. The supernatant was diluted 2-fold in warm water, neutralized to pH 7 with 2M NaOH solution and finally dialyzed against ultrapure water (MWCO: 14 kDa, Roth AG) for 5 days. Then, the purified Gel-MA was lyophilized, and stored away from light at -20 °C until use. The degree of substitution was estimated to be 110.18 mmol of MA per gram of gelatin with ^1^H-NMR in D_2_O using internal standard 3-(trimethylsilyl)-1-propanesulfonic acid (DSS).

### 4.2 Photorheology

Photorheology was carried out on an Anton Paar MCR102 rheometer equipped with a 25 mm stainless steel parallel plate and quartz glass floor. Omnicure Series1000 lamp (Lumen Dynamics) with 400 nm filter (FB400-40, Thorlabs) was used as light source with 10 mW cm^−2^ intensity at the sample location measured with a photodiode power sensor (S140C, Thorlabs). Oscillatory measurements were performed in triplicate with a 200 µm gap, at 1 Hz frequency, and 1% strain, and using 100 µL of photoresin. Measurements were performed at 37°C to avoid thermal gelation, in the dark, and in the presence of a water-soaked tissue to prevent samples from drying. Light irradiation was started after 60 s.

### 4.3. Cell culture

Human foreskin fibroblasts (HFF-1, SCRC-1041 ATCC) and human embryonic kidney 293 cells (HEK293) were cultured in phenol-free DMEM High glucose (Capricorn Scientific), supplemented with antibiotic antimycotic (A5955, Sigma-Aldrich), and 10% heat inactivated fetal bovine serum (FBS) (Thermo Fisher). Cells were maintained in a humidified CO2 incubator at 37 °C and 5% CO_2_. The media was changed every other day, and cells were used at passage 10-17.

### 4.4. CCK-8 assay

HFF-1 were seeded at 10,000 cells per well in 96 well plates, and left to adhere overnight in phenol-free media. The following day 100 µL of media supplemented with 10 µL of the inhibitor at 0.2, 2 or 20 mM (n = 4) from DMSO stock solutions was added to the wells. After 2 h of incubation, the wells were washed with 100 µL of fresh phenol-free media supplemented with 10 µL of CCK-8 solution. After 2 h of incubation, the absorbance signal at 490 nm was read. For delayed toxicity, the CCK-8 solution was added after 24h. Blank (no cells), negative controls (cells, no TEMPO, DMSO), and positive controls (media supplemented with 20% EtOH) were included in the experimental setup. For the experiment with radical formation, phenol-free media was supplemented with 0.05% LAP, and the wells were irradiated for 2 min in a UV box (30 mW cm^-2^, 365 nm). 30 min after irradiation, the wells were washed with 100 µL of fresh phenol-free media supplemented with 10 µL of CCK-8 solution.

### 4.5. Samples preparation

Freeze-dried Gel-MA resin was dissolved at 10% in PBS at 37 °C, with LAP at 0.05% (2.5% stock solution in PBS) and 1.5 mM 4cTEMPO (150 mM stock solution in DMSO) and then filter sterilized. Cells were trypsinized, counted, spun down and resuspended at 37 °C in Gel-MA solution to attain the desired cell-laden bioresin. 200 µL of the bioresin was then pipetted into ethanol sterilized glass test tubes (5 mm internal diameter), and a custom cap (**Supplementary Information, Figure S2**) was then used to seal the vial, remove the air-resin interface and hence avoid the Pandoro effect (printing defects derived from formation of oxygen gradients via air-resin interface).^22^ Samples were left 15 min at room temperature to gel prior to printing. For the prints with iodixanol, 20% Gel-MA with LAP at 0.1% in PBS was mixed with IDX 60% solution (OptiPrep, Sigma).

### 4.6. TVAM setup

Bioprinting was performed on a custom setup, as previously described^15,17^. A High Power Laser 399 nm 8 W Fiber Coupled Laser (CivilLaser, China) was used as light source, expanded and projected on a high-speed digital micromirror device (DMD) (VIS-7001, Vialux) which then projects the tomographic patterns to the printing plane via a 4f system (150 mm and 100 mm plano-convex lenses) with a Fourier stop to filter out higher diffraction orders. The pixel size at the image plane was measured to be 20.45 × 20.45 µm. The DMD was synchronized with the high-precision rotation stage (X-RSW60C, Zaber) via an Arduino Nano Every.

### 4.7. Pattern optimization

Pattern optimization was performed as reported by Zhang et al.,^15^ incorporating scattering correction into Dr.TVAM ray-tracing optical framework using experimentally measured and cell-specific scattering coefficient and anisotropic factor. Measurements of cell scattering properties were performed on a goniometric setup as previously reported.^15^ Optimization for TVAM-in-a-chip approach combined scattering correction with recent implementations regarding use of square vials and overprinting scenarios.^10,18^

### 4.8. TVAM bioprinting

Vials with cell-laden resin were prepared as previously described, mounted onto the custom TVAM setup with a water bath to reduce artifacts (**Supplementary Information, Figure S9**) derived from glass vial imperfections. After printing, the vials were heated by dipping them into a water bath at 37 °C. Warm PBS was gently pipetted into the glass tubes to wash away the unpolymerized resin and recover the printed samples which were then readily transferred to complete DMEM media (see Cell culture section). A blue dextran solution in PBS was used to assess channel perfusability. All cell-laden prints were performed with a rotating speed of 6 s per turn, 20 turns, and a peak laser intensity (255 greyscale value) of 45-88 mW cm^-2^. Small intensity adjustments (≤ 10%) were applied over the session, possibly reflecting partial inhibitor depletion through interactions with extracellular or cell-associated reducing species.

### 4.9. Dose Test

Dose test was performed using a static (non-rotating) cuvette with a 5 mm path length, and a maximum intensity (255 greyscale value) of 50-75 mW cm^-2^. The pattern displayed a 5×5 grid of 0.6 mm squares separated by 0.3 mm with a greyscale value going from 255 to 15 with jumps of 10 (**Supplementary Information, Figure S3**). In Figure 1D-i, for normoxic condition and standard resin (10% Gel-MA, 0.05% LAP, no cells, no TEMPO) the exposure time was chosen to be 8 seconds to have a clear presence of overexposed, underexposed and completely unpolymerized areas. Hypoxic condition was obtained by bubbling N_2_ in the Gel-MA solution for 2 minutes. For the dose tests of Figure 4C-i, a max intensity (255 greyscale value) of 75 mW cm^-2^ and 80 s exposure time was chosen for the 4cTEMPO condition. For the cuvettes without inhibitor, 8 s at 15 min and 5 s at 15 min – 30 min exposure times were tested, based on the ratio found in Figure S8.

### 4.10. Imaging

Images of the printed vascular constructs were obtained with a Fujifilm X-T3 camera. Dose test images were obtained with an acA2440-75um (Basler) camera mounted behind the vial holder in the TVAM setup. Confocal images were obtained with a Leica SP8 inverted microscope using HC PL Fluotar 10x/0.3 objective. Constructs (n = 3) were cut at the middle with a scalpel after 1 or 3 days of culture, and incubated in FluoroBrite DMEM supplemented with 1:2000 calcein-AM, 1:500 ethidium homodimer-1 and 1:1000 Hoechst 33342 for 3011min prior to confocal imaging. Whole construct sections were imaged via tile-scan function, with 100-300 µm z-stack and 10-15 µm z-step. Viability was calculated as 1 - EthD-1 area / Hoechst area.

### 4.11. Simulated oxygen depletion

Oxygen depletion in the bioresin was modelled numerically in Python (NumPy, pandas and Matplotlib). The medium was treated as a closed, well-mixed system with no oxygen resupply. The dissolved oxygen concentration [O_2_] therefore decreased according to d[O_2_]/dt = −ρ·OCR([O_2_]), where ρ is the cell density (2 × 10^7^ cells mL^−1^). The per-cell oxygen consumption rate followed Michaelis–Menten kinetics, OCR = OCR_max·[O_2_]/(K_m + [O_2_]), with K_m = 2.5 µM and OCR_max set to 1, 5, 15, 50 or 100 amol s^−1^ cell^−1^. The equation was integrated with an explicit Euler scheme (Δt = 1 s) over 60 min, starting from an initial concentration of 0.20 mM, and concentrations were constrained to be non-negative.

### 4.12. Statistical analysis

Data are presented as mean ± standard deviation (SD). Statistical analysis was performed using GraphPad Prism 11 and statistical significance was determined using one-way Welch’s ANOVA with multiple comparisons or two-way ANOVA with multiple comparisons (Significance levels: ns, p > 0.05; * p ≤ 0.05; ** p ≤ 0.01; *** p ≤ 0.001; **** p ≤ 0.0001).

## Acknowledgements

This work was supported by the Swiss National Science Foundation under grant number 10007068 “Neural precision Holographic Volumetric Additive manufacturing”.

