## Supplementary Information for "Out of breath: overcoming oxygen depletion in high-cell-density volumetric bioprinting"

**E-mail:** riccardo.rizzo@epfl.ch, christophe.moser@epfl.ch


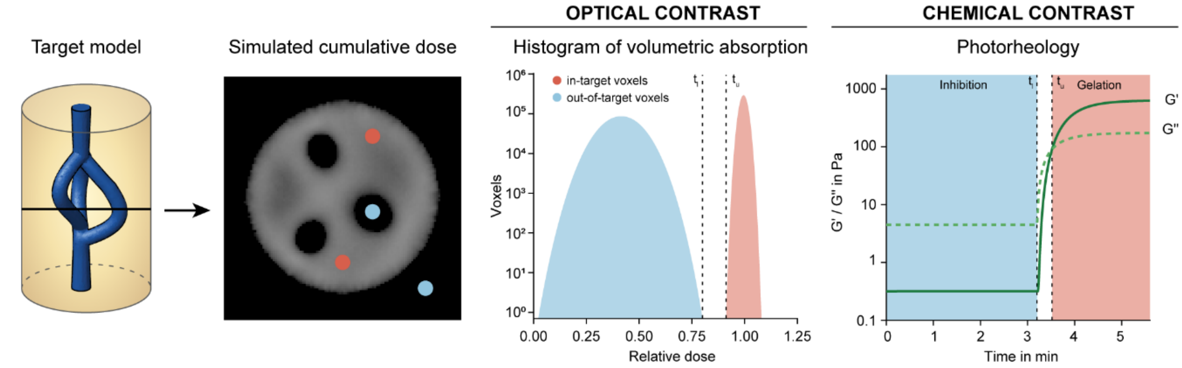



**Figure S1**. **Optical and chemical contrast in TVAM**. Target vascular model and the simulated cumulative dose in its middle cross-section (left), with the corresponding idealized schematic of optical and chemical contrast (right). Out-of-target voxels (blue), both outside the construct and within the channels, must receive a dose below the lower threshold $t_l$, while in-target voxels (red) must receive a dose above the upper threshold $t_u$. Dr.TVAM optimization separates the two dose distributions, opening a gap between them: this is the optical contrast. This contrast ultimately results in a successful print if the resin has an inhibition dose, given by the inhibition of oxygen or external inhibitors, within which no polymerization occurs ($t_l$), and a gelation dose ($t_u$) above which the voxel is polymerized and cannot be washed away: this is the chemical contrast.

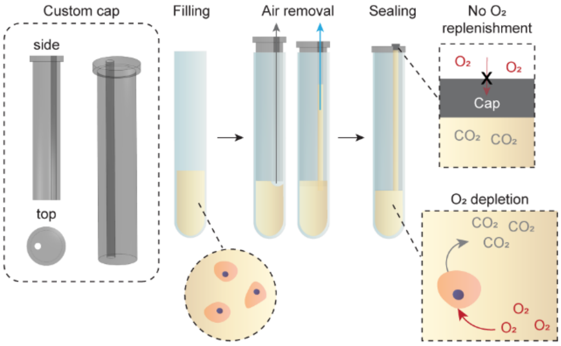



**Figure S2**. **Custom cap to prevent *Pandoro effect***. The custom cap eliminates the air–resin interface, which is the primary source of oxygen exchange and, consequently, inhibitor gradient formation. This configuration allows cells to deplete oxygen homogeneously throughout the resin, preventing the formation of the oxygen gradient responsible for the *Pandoro effect*.

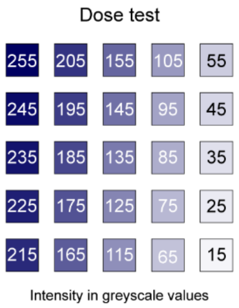


**Figure S3**. **Dose test array**. Squares of different average intensity, ranging from a greyscale value of 255 (100% of max dose) to 15 (5.9% of max dose), are projected for a time t onto a static cuvette containing the photosensitive resin.

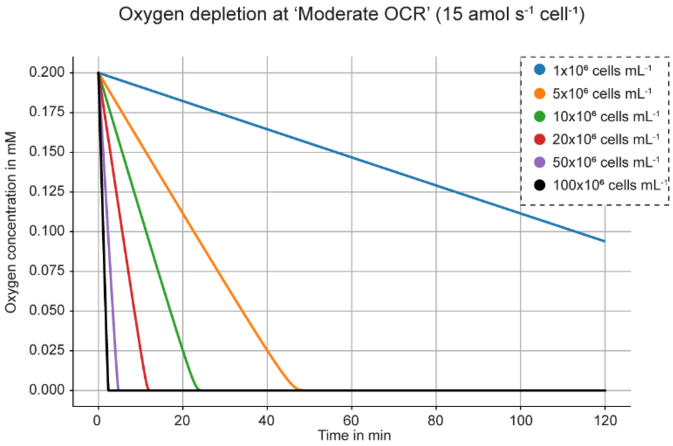


**Figure S4**. **Oxygen depletion at different cell densities**. Simulated oxygen depletion over time in bioresin containing increasing cell concentrations (1 to 100 $x10^6$ cells $mL^{-1}$) with moderate (15 amol $cell^{-1}$ $s^{-1}$) oxygen consumption rate.

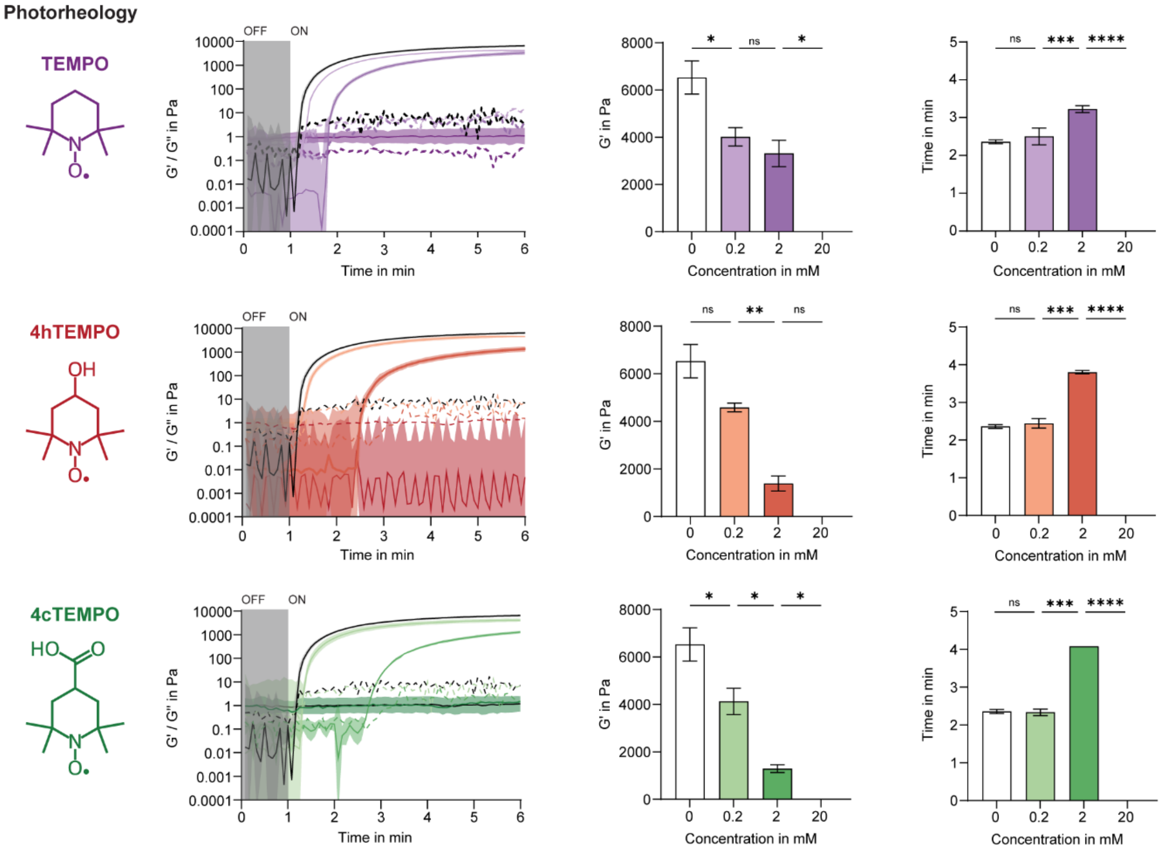


**Figure S5**. **Tunable inhibition with TEMPO derivatives.** Photorheology (left column), storage modulus (center column) and time to gelation (right column, time to reach 30% of final storage modulus) of Gel-MA 10% in the presence of 0, 0.2, 2 and 20 mM of TEMPO (purple), 4-hydroxy-TEMPO (red), or 4-carboxy-TEMPO (green). Illumination at 400 nm (10 mW $cm^{-2}$) is initiated after one minute.

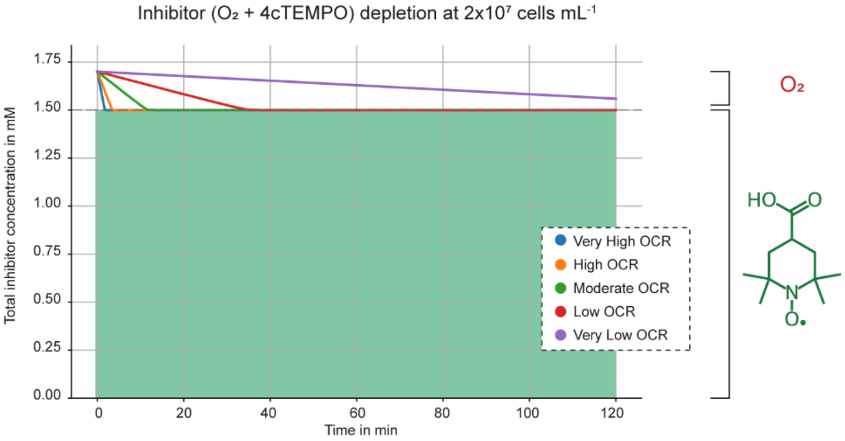


**Figure S6**. **Oxygen depletion with external inhibitor**. Simulated oxygen depletion over time in bioresin containing 1.5 mM 4cTEMPO. A large excess of the stable nitroxide provides a constant source of inhibition. Independently of the cells’ OCR, the total maximum variation of inhibitor (oxygen + 4cTEMPO) is therefore strongly reduced (from ~1.7 to 1.5 mM).

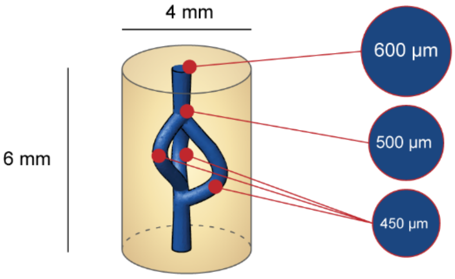


**Figure S7**. **Vascular model.** Details of vascular model outer dimensions, and channel diameters.

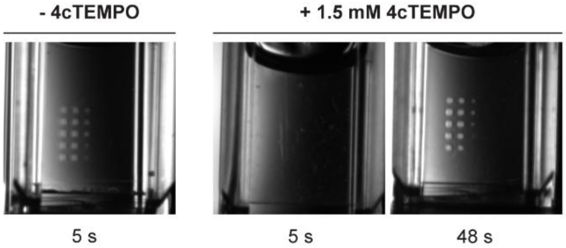


**Figure S8**. **Dose test with inhibitor**. Dose test comparison of cell-free 10% Gel-MA / 0.05% LAP resin without and with 1.5 mM 4cTEMPO at peak intensity 50 mW $cm^{-2}$. The addition of 1.5 mM 4cTEMPO requires ~9-10x more dose to achieve similar polymerization. Given the same patterns, laser intensity and rotating speed, this translates to a ~9-10x increase in printing time.

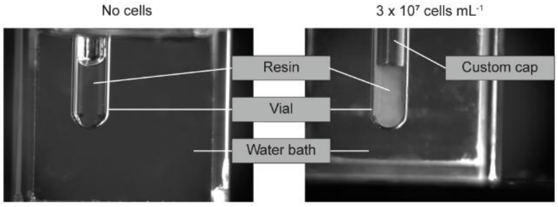


**Figure S9**. **Vials in printing setup.** Vials without (left) and with (right) cells in water matching bath. In the presence of cells, the custom cap eliminates the air-resin interface to avoid oxygen exchange and the *Pandoro effect*.
